# Optical Assessment of Egg Nutritional Content from Carotenoid Green-Light Spectroscopy

**DOI:** 10.64898/2026.12.08.771730

**Authors:** Zijia Jin, Katarina Kondratowicz, Anna Nemenov, Zhenyu Dong, Carol Readhead, Paresh Kumar Samantaray, Santosh Kumar, Simon Mahler

## Abstract

Eggs are among the most widely consumed foods worldwide, with more than 3.5 billion eggs per day. To meet the demand, production often relies on intensive farming practices (cage confinement, high-density housing, and low-cost diet), raising animal welfare concerns and diminishing nutritional quality. Yolk carotenoids content which contributes antioxidant and anti-inflammatory health benefits, depends on the hen’s genetics flock, housing, and diet. However, its measurement requires breaking the egg. We present a rapid, fully non-invasive, all-optical method for assessing carotenoid content without compromising edibility. The method, originating from Raman scattering, can distinguish between low-cost produced eggs (caged, high-density, low-quality feed), free range, organic, and pasture-raised (golden yolks). Using camera images alone, the system distinguished eggs from caged, free-range and organic hens with more than 90% accuracy (N = 152). Such rapid, non-destructive screening supports transparent labeling, welfare-oriented purchasing and nutritional quality control at the scale of global egg production.

## Introduction

Avian eggs, especially chicken, are among the most widely produced and consumed foods worldwide, serving as an important source of dietary protein, lipids, vitamins, and minerals^1–3^. Worldwide egg production exceeds 4 billion eggs per day, totaling more than 1.3 trillion eggs annually, an enormous scale of production^4^. To meet the high demand, egg production often relies on intensive farming practices, including confinement in cages, high-density housing, and diets primarily from low-cost ingredients^5,6^. Although these practices improve operational efficiency, they raise ethical concerns on animal welfare, as hens are caged in high-density housing and have limited opportunities for natural behaviors such as foraging, dust bathing and nesting.

While housing conditions can affect the hen’s welfare, factors influencing the eggs nutritional content is more complex and depends on genetics, production systems and diet^7,8^. Native chickens raised in low-input systems and pasture-foraging hens receiving nutrient-rich supplements can produce eggs with higher micronutrient and carotenoid content than commercially raised chickens fed conventional diets^8^. The nutritional difference in eggs depends largely on what the hens eat^7–9^. While protein and fat contents are similar across production systems, vitamins, omega-3 and carotenoid contents can vary substantially with dietary composition and other production-related factors^9–11^. Access to pasture does not guarantee substantial carotenoid intake, therefore, free-range eggs are not guarantee to contain high amount of carotenoids^12^.

Carotenoids are a large family of natural, fat-soluble organic pigments that produce bright red, orange, and yellow colors in plants, algae, fungi, and bacteria^13,14^. They are naturally occurring pigments found in a variety of foods, including vegetables (carrot, pumpkin, squash, or sweet potato), leafy green vegetables, and egg yolks^14,15^. They are of nutritional interest because of their antioxidant properties and potential contributions to human health^13,16,17^, including eye health and protection against oxidative stress. Dietary carotenoids include α- and β-carotene, lycopene, lutein, zeaxanthin and β-cryptoxanthin^17,18^.

In eggs, carotenoids contribute to yolk pigmentation^2,7,11,18^, arising mainly from lutein and zeaxanthin, synthetic xanthophylls in commercial diets, and β-carotene which get converted it into vitamin A. Consequently, consumers may favor eggs with deeply colored golden-orange yolks, often marketed as “golden yolk” or premium eggs^2,7^; being associated with higher concentrations of dietary pigments. However, yolk color is not always correlated with carotenoid content (Supplementary Note S3). Eggs marketed for their golden yolks typically have the highest price, followed by organic eggs, free-range or pasture-raised eggs and caged-produced eggs, which typically have the lowest price^19^. <u>Despite the enormous production scale and substantial price differences between eggs, practical (non-invasive, rapid, inexpensive and accurate) methods for assessing egg nutritional characteristics are lacking</u>^20^. Conventional nutritional analyses require sample preparation or destructive procedures^20,21^.

Verifying such claims is a sustainability challenge. Price premiums reward production systems with higher welfare standards and more diverse diets but also create incentives for mislabeling, and organic certification relies largely on paper trails and audits^22^. A rapid non-destructive test applicable to every egg would support label verification, consumer transparency and nutritional quality control across the supply chain.

In this paper, we present an all-optical method (brightfield imaging^23^) for detecting carotenoid-associated optical signals in intact chicken eggs. The method is rapid (less than a second), non-invasive and inexpensive. We demonstrate the potential of the method to distinguish between low-cost produced eggs (caged eggs), free-range or pasture-raised, and organic eggs by comparing eggs from different sources, and pave-the-way for examining discrepancies between the marketed labels and measured signals. Carotenoid-associated signals were detected under green illumination (*λ* = 530 nm). Ultraviolet, violet, blue and red illuminations did not provide comparable selectivity.

To demonstrate effectiveness of the method, caged eggs were injected with β-carotene as a model carotenoid, which produced a clear red signal in all seven eggs tested, supporting the hypothesis that the difference between caged and organic eggs reflects carotenoid content. Finally, we tested the accuracy of our optical method in differentiating between low-cost and organic eggs and obtained a classification accuracy of 93% from N = 152 eggs. Together, we position our system as a practical method for assessing the nutritional characteristics and carotenoid content of eggs.

## Results

### Green-light transillumination of intact eggs

Figure 1A illustrates the experimental configuration of our all-optical imaging system (more details in the Methods). It employs brightfield imaging, also called egg candling^24,25^. In brightfield imaging (egg candling), contrast arises primarily from the attenuation of light by the sample^23,24^. This approach offers a simple, fully non-invasive, optical configuration for acquiring images of intact eggs^24,25^. Laser speckle contrast imaging has been used for detecting blood flow in vessels and non-invasively measuring the heartbeat of chick embryos^23,26–28^. However, it provides monochromatic images without spectral information. Brightfield imaging is established in the food industry; for example, it has been investigated for the sexing of chick embryos^29,30^, including fluorescence-based approaches^31^, with heterogeneous results^32,33^. Related approaches include extraction-based spectrophotometry of yolk carotenoids and fluorescence of eggshell pigments^34,35^, including excitation-emission spectra from 250 to 800 nm^36^.

**Fig. 1:**
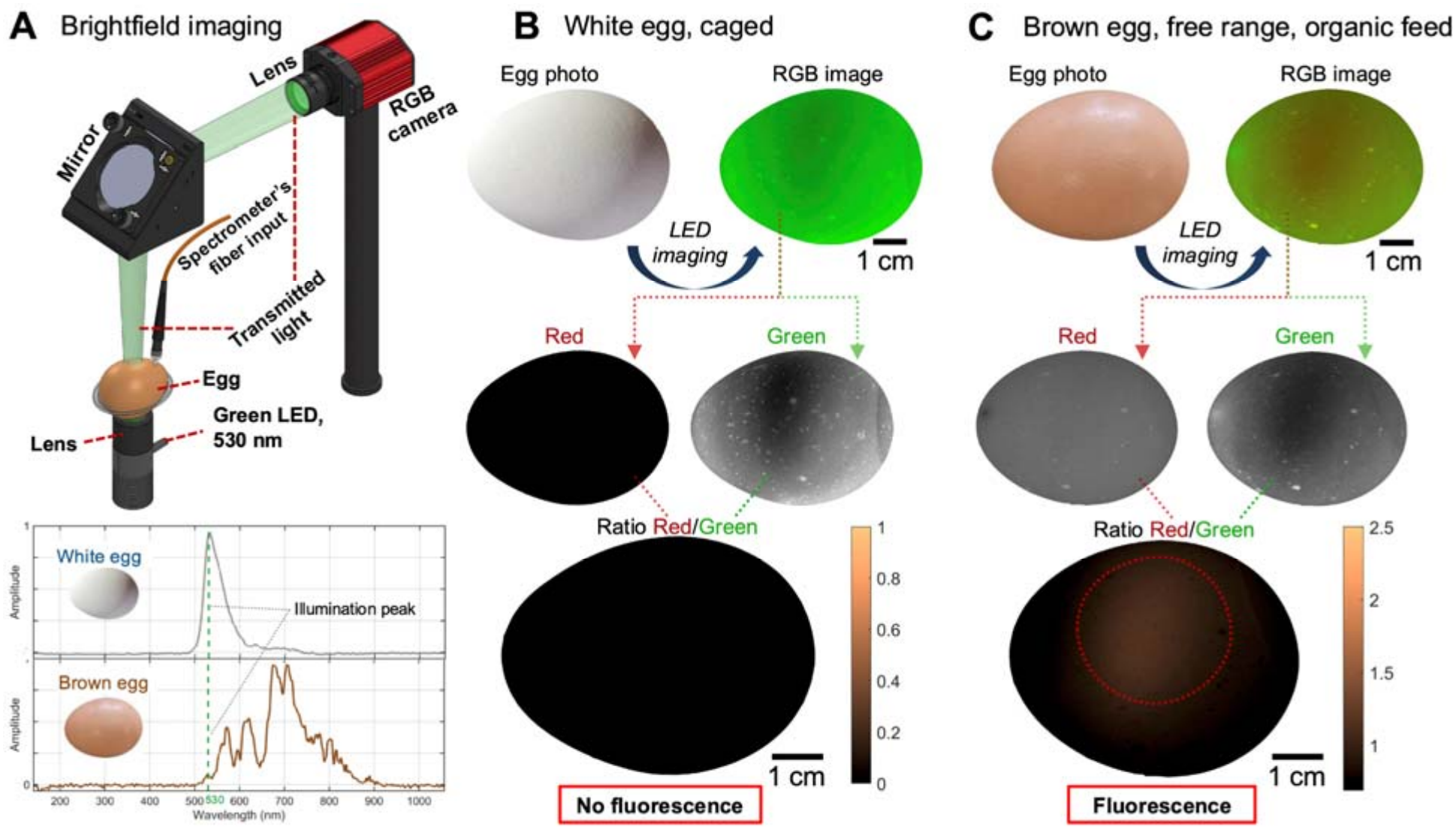
Experimental arrangement and typical results of green LED imaging for detecting carotenoid-associated signals. **A**. Experimental arrangement of the green LED brightfield imaging system. **B**. Typical results from a white, caged egg, showing no red signal. **C**. Typical results from a brown, free range, organic feed brown egg, showing a red signal at the center.

Figures 1B and 1C show typical signals from a white, caged egg and a brown egg from free-range hens fed an organic, soy- and corn-free diet. Only green light is transmitted through the white egg, whereas the brown egg shows a red signal at its center. This red signal lies at longer wavelengths than the main emission band of the green illumination; it includes light re-emitted within the egg and the long-wavelength tail of the illumination, which is transmitted preferentially when carotenoids absorb its green part. Because the camera red channel extends down to approximately 575 nm, it also records part of the carotenoid-dependent band at 555-577 nm (see Origin of the spectral features); we therefore refer to it as a carotenoid-associated red signal rather than strictly as fluorescence.

To quantify the red signal, we defined a red-to-green ratio by dividing the intensity measured in the camera’s red channel by that measured in the green channel. This ratio represents the red-shifted signal (originating from fluorescence or Raman scattering) relative to the green-channel signal, which is associated with light absorption. As illustrated in the green channel of Fig. 1, the egg yolk typically absorbs more light than the surrounding elements. Therefore, analyzing the ratio between the two channels helps identify whether the red-shifted signal spatially overlaps with the yolk.

The spectrum of the white egg (Fig. 1A, lower panel) shows a single peak at 533 nm (FWHM = 43 nm), corresponding to the transmitted green LED (measured peak 533 nm, 35 nm FWHM). In contrast, the brown egg exhibits peaks at 560 nm (FWHM = 23 nm), 615 nm (FWHM = 28 nm), 675 nm and 705 nm (combined FWHM of the last two, 65 nm), together with weaker features. Their origins, which include the eggshell pigment protoporphyrin IX and carotenoids, are discussed below and summarized in Table 3.

### Optical response of eggs from different production systems

We compared eggs from different production systems (caged, free-range, organic and pasture-raised) with white and brown shells (Fig. 2, Table 2); five eggs per category gave similar results. Caged white eggs (Figs. 2A, 2B) showed only the transmitted green light (peak near 530 nm). In contrast, the organic, pasture-raised white egg (Fig. 2C) showed a red region overlapping the yolk, a broadened band shifted to 560 nm (FWHM ≈ 45 nm) and additional peaks at approximately 635, 677, 705 and 775 nm, of which 677 and 705 nm were the most prominent. Because white eggshells contain little pigment, the red-signal in Fig. 2C must originate largely from within the egg (e.g. carotenoids). Relative band intensities support this conclusion: eggshell protoporphyrin IX in white shells emits more strongly at 632 nm than at 673 nm^35^, whereas the organic white egg showed dominant bands at 677 and 705 nm with only a weak band at 635 nm.

**Fig. 2:**
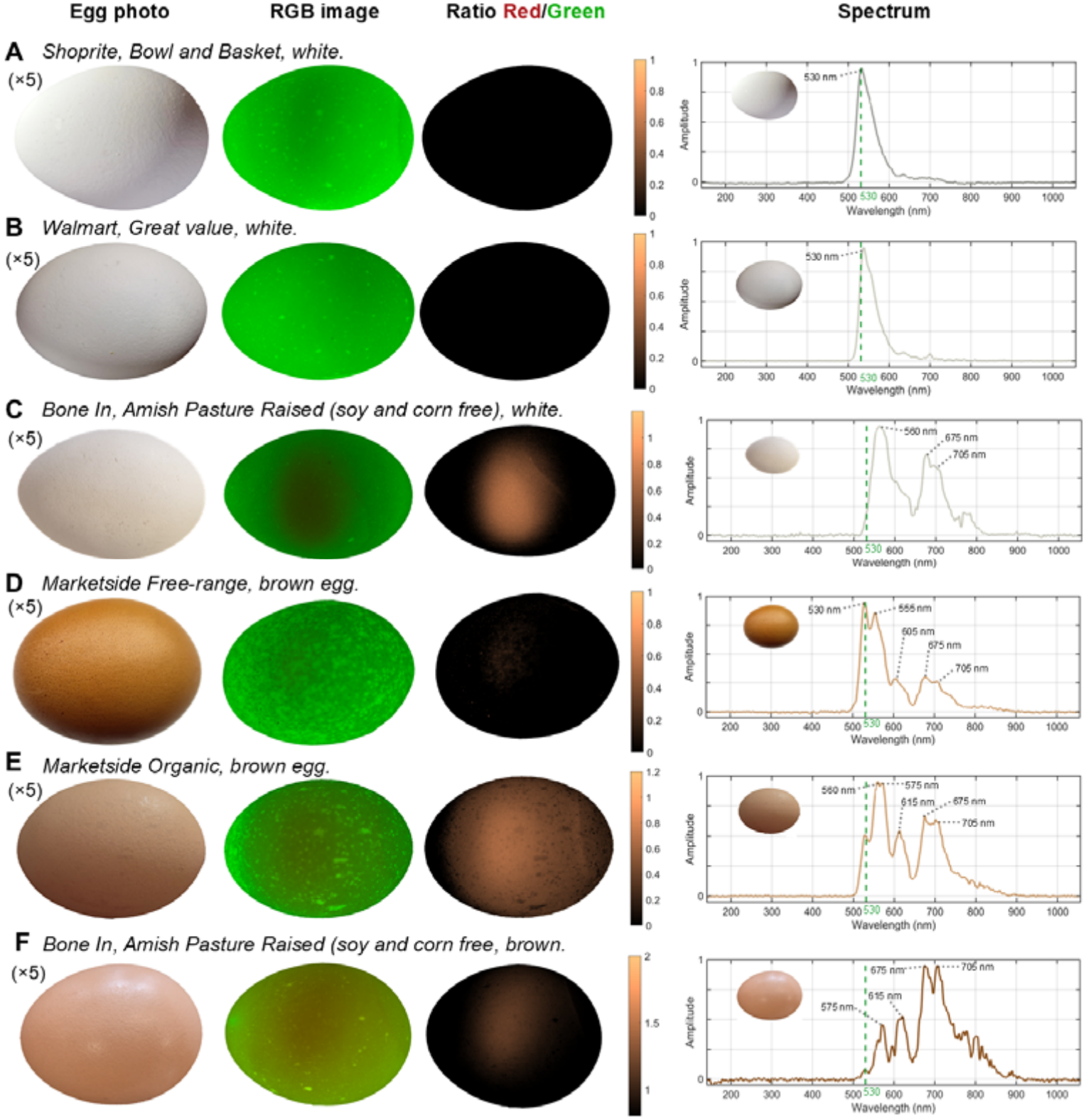
Typical optical responses from six different sources of eggs. (A) ShopRite Bowl & Basket white eggs, (B) Walmart Great Value white eggs, (C) Bone In organic and pasture raised white eggs, (D) Marketside free-range brown eggs, (E) Marketside organic brown eggs, and (F) Bone In organic and pasture raised brown eggs (soy and corn free fed).

Among the brown eggs (Figs. 2D-2F), the free-range egg showed weak peaks at 555, 605, 675 and 705 nm which are not visible in the red signal of the camera. The organic egg showed a red signal across a large area of the egg, with dominant peaks at 560 and 575 nm. The organic, pasture-raised egg from corn- and soy-free diet showed the most intense, yolk-localized signal, with dominant peaks at 675 and 705 nm. Bands near 560, 675 and 705 nm were common to all eggs from carotenoid-rich diets (Figs. 2C, 2E, 2F).

### Dependence on illumination wavelength

Next, we imaged a caged white egg and an organic brown egg under five LED wavelengths: 395 nm (UV), 415 nm (violet), 470 nm (blue), 530 nm (green) and 625 nm (red) (Fig. 3; Methods). Under UV and violet illumination, both eggs showed similar spectral emissions dominated by a peak (band) near 675 nm, with an additional band at 635 nm in the white egg. Differences emerged at longer wavelengths: under blue illumination, the brown egg showed additional peaks at 715 and 780 nm, and the differences were most pronounced under green illumination, where the white egg showed only transmitted light and the brown egg retained a strong signal with additional peaks near 575 and 615 nm. Under red illumination, neither egg showed a signal beyond the illumination peak (Fig. 3C).

**Fig. 3:**
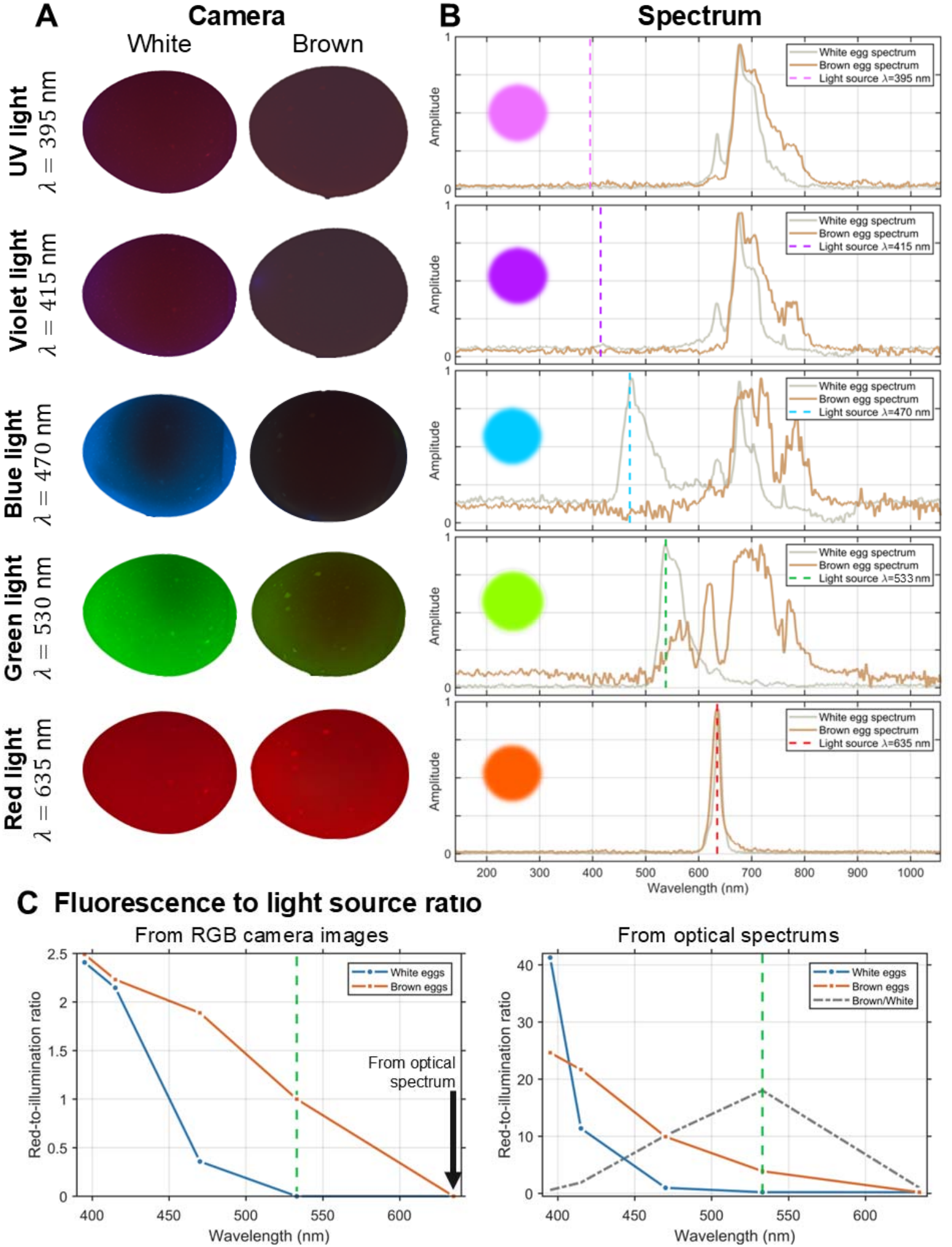
Optical signal as a function of the source wavelength. **A**. Intensity distribution results from RGB camera images. **B**. Spectrum results from the optical spectrometer. **C**. Ratio between the red signal and the illumination signal obtained from RGB camera images (left) and optical spectrum (right).

This wavelength-dependent behavior of the optical spectrum is consistent with the absorption spectrum of protoporphyrin IX (PpIX), the primary eggshell pigment in brown eggshells and, at lower concentrations, in white eggshells^35,37^. PpIX is most efficiently excited through its Soret band near 400 nm and exhibits emission peaks at approximately 632 and 673 nm. In brown eggshells, the 632 nm emission band is preferentially reabsorbed due to the higher pigment concentration, resulting in a dominant emission band near 675 nm^35^, as observed under UV and violet illumination. In contrast, green light excites PpIX primarily through its weaker Q bands, reducing the contribution of eggshell fluorescence and allowing differences associated with the egg contents, particularly carotenoid content, to become more apparent. Consequently, green illumination provides the clearest differentiation between egg content types.

Figure 3C quantifies the red-to-illumination ratios, showing that green illumination provides the greatest contrast between white and brown eggs. See Methods for details. These findings suggest that the optical response depends on both excitation wavelength and egg type. Shorter wavelengths (<470 nm) may excite compounds common to different egg types, potentially originating from the eggshell or egg white, whereas green illumination appears to better reveal differences associated with carotenoid content. The absence of a discernible response under red illumination may indicate insufficient excitation of the relevant fluorophores. However, these findings are preliminary, as the measured response can also depend on absorption and scattering of light.

Further studies using broader excitation wavelengths, quantitative absorption and scattering measurements, and different level of light coherence (e.g. lasers) are needed to clarify the underlying mechanisms. Since the present study used incoherent light sources, investigating the influence of illumination coherence using lasers with tunable coherence or spatiotemporal modes^38,39^ could provide an interesting direction for future research.

### Injection of β-carotene into a caged white egg

We characterized a carotenoid formulation: cold-water-dispersible supplement standardized to 1% β-carotene (Methods, Supplementary Note 1). In ethanol, it showed the monomeric β-carotene band (maximum at 447 nm) with negligible absorbance at 530 nm, whereas dispersed in water it showed a broadened band red-shifted to 496 nm, characteristic of aggregated β-carotene, with absorbance at 530 nm of 52-56% of the maximum (Fig. S1). Similar red shifts, to 540 nm for β-carotene and 528 nm for zeaxanthin, occur when carotenoids aggregate in aqueous protein (e.g. bovine serum albumin) solutions^40^.

We injected a similar suspension of 1% β-carotene (using phosphate buffered saline (PBS) as solution) into caged white eggs that initially showed no red signal (Fig. 4A; Methods). Neither BSA nor PBS reproduces the yolk environment, where carotenoids are bound mainly to lipoproteins, so this comparison is qualitative. The injected β-carotene was around 0.4 mg per egg, comparable to the typical carotenoid content of a yolk^34^. After injection, the camera image displayed a strong, localized red signal at the injection site, and the bands near 635, 675 and 705 nm, weakly present before injection, increased substantially, while the transmitted illumination peak shifted from 530 to 565 nm (Fig. 4B). Because the 635 and 675 nm bands coincide with eggshell PpIX emission^31,35^, part of this increase may arise from enhanced light scattering by the injected particles, which will be quantified with excipient-only (placebo) injections.

**Fig. 4:**
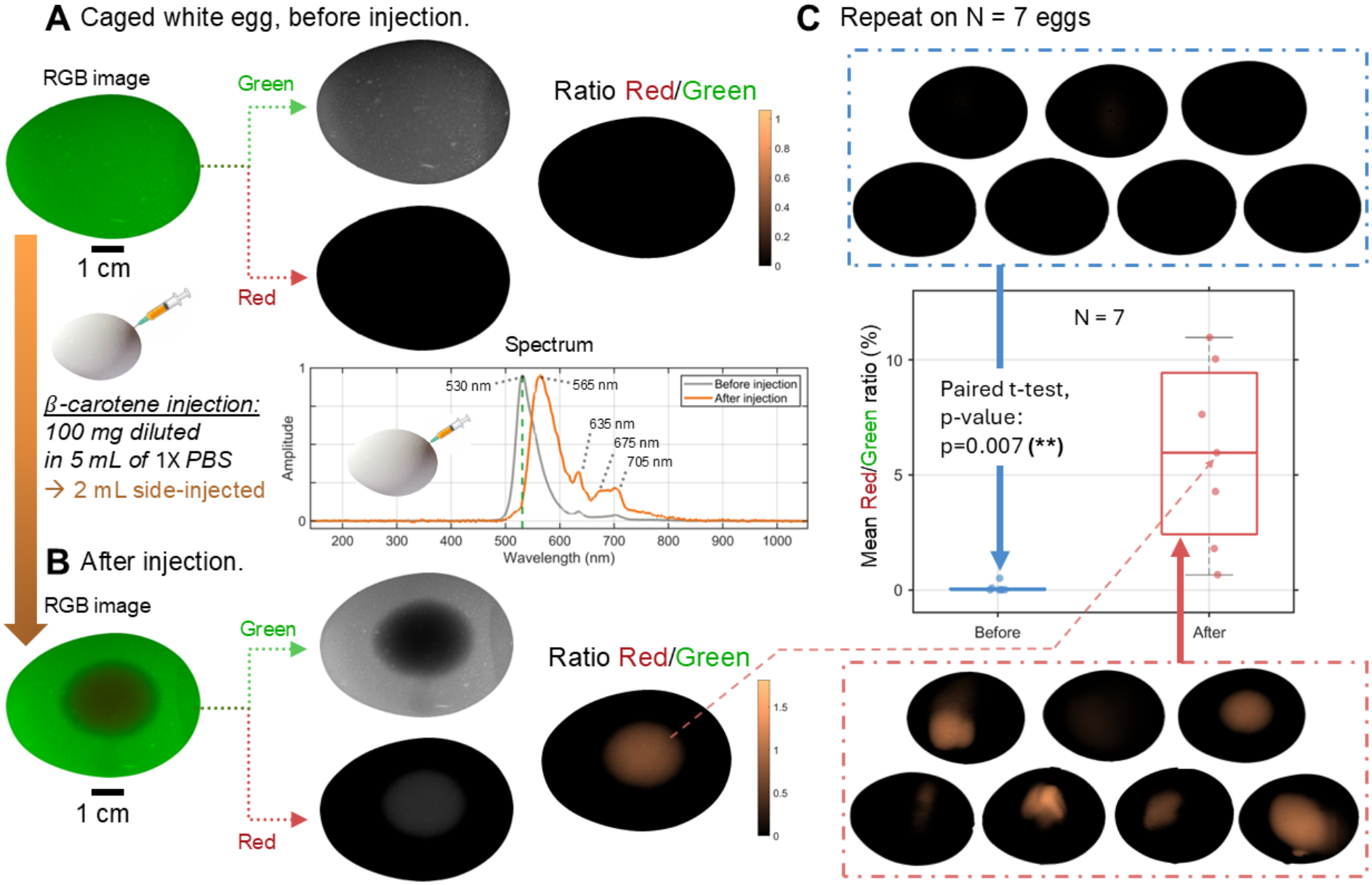
Changes in the red signal in a caged white egg after β-carotene injection. **A**. RGB camera image and optical spectrum from a caged white egg showing no red signal. **B**. Results from the same white egg after injection of β-carotene. As evident, a red signal can be observed in the center of the egg. **C**. Ratio red-to-green from seven injected eggs.

The injection procedure was repeated across seven eggs (Fig. 4C), with a similar amount of β-carotene injected. All seven eggs exhibited an increase in the average red-to-green intensity ratio following injection. A paired t-test performed on the data resulted in a p-value of p=0.007, i.e. a two-star significance level (**, i.e. p-value < 0.01). The null hypothesis was *H*_0_ : the injection produces no difference in the mean red-to-green intensity ratio before and after injection, whereas the alternative hypothesis *H*_*a*_ stated that the injection would increase the ratio. A one-sided Wilcoxon signed-rank test, which does not assume normally distributed differences, provided same conclusion (p = 0.0078). The magnitude of the p-value, not attaining a four-star significance is attributed to the technical challenges of the injection (see Methods).

### Origin of the spectral features

The features observed under green illumination (Table 2) can be grouped by origin (Table 3 and Supplementary Table S1). The bands at 605-620 and 632-637 nm, and at least part of the 673-677 nm band, coincide with eggshell PpIX emission, which spans approximately 560-720 nm under green excitation^31,35^; consistent with a shell origin. The 615 nm band had similar intensities in all brown eggs, and weak bands near 637 and 700 nm were present even in caged white eggs. In contrast, the features at 555-577 nm were absent from caged white eggs, weaker in the free-range brown egg and strongest in eggs from carotenoid-rich diets, and are therefore most directly related to carotenoid content.

Two carotenoid-dependent mechanisms can produce these features. First, carotenoids can absorb the short-wavelength side of the illumination, so that the light transmitted through the egg is red-shifted. We modeled this spectral filtering as:

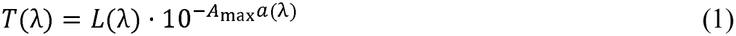

where *L*(λ) is the measured emission spectrum of the LED, *a*(λ) is the normalized absorbance spectrum of the carotenoid, which we extracted from our UV-Vis measurements of β-carotene (Supplementary Note 1), and *A*_max_ is the peak absorbance along the optical path (Supplementary Note 2). Because the LED has an extended long-wavelength tail, the transmitted peak shifts to 553-577 nm for *A*_max_ ≈ 3.5-6 with the green-absorbing spectrum of aggregated β-carotene (Fig. S2), within the range estimated for a whole yolk (Supplementary Note 3), whereas monomeric β-carotene, which absorbs little beyond 520 nm, produces no shift. Consistent with this model, β-carotene injection shifted the transmitted peak of a caged white egg from 530 to 565 nm (Fig. 4B).

Second, the positions of the 555-577 nm features coincide with the resonance Raman bands of carotenoids excited at 530 nm: the *ν*_3_ (CH_3_ rocking, ≈1005 cm^−1^), *ν*_2_ (C-C stretching, ≈1157 cm^−1^) and *ν*_1_ (C=C stretching, ≈1525 cm^−1^) modes are expected at 560, 565 and 577 nm^41^ (563, 568 and 580 nm for the measured LED peak at 533 nm). Carotenoid Raman scattering is enhanced near resonance, whereas carotenoid fluorescence quantum yields are only ≈10^−4^. LED-excited carotenoid Raman measurements have been demonstrated in skin with spectrally filtered LEDS^41^, and 532 nm excitation is near-optimal for quantifying carotenoid-protein complexes in aqueous solution^40^. With narrowband (laser) excitation, absorption cannot shift the transmitted line, whereas Raman bands appear at fixed shifts from it; measurements at two excitation wavelengths (for example, 520 and 532 nm) will therefore separate the two contributions (Supplementary Table S3). In either case, the 555-577 nm features depend on the carotenoid content of the egg.

The band at 700-715 nm, which dominated in the organic white egg, suggests an additional emitter within the egg, possibly carotenoid S1 emission (the zeaxanthin S1 energy, 14,030 cm^−1^, corresponds to ≈713 nm).

### Accuracy in Detecting Premium Chicken Eggs

Based on the previous observations, we developed an algorithm that classifies RGB camera images into three groups according to their red-signal pattern (Methods): no detectable signal (Group 1, typically caged eggs), a diffuse signal (Group 2, typically free-range eggs) and a concentrated signal over the yolk (Group 3, typically pasture-raised or organic eggs with golden yolks). A total of N=152 eggs were imaged comprising n_1_=51, n_2_=29, and n_3_=60 eggs in Groups 1, 2, and 3. Table 1 summarizes the classification results. Overall, the algorithm demonstrated good classification performance, achieving an average accuracy of 93% across the three groups. The sensitivity and precision were above 90% for both group-1 and group-3 classifications. For group-2, sensitivity and precision achieved 85% and 88%, less than the two other groups.

**Table 1:** Classification results of the proposed algorithm for the three egg groups based on RGB camera images.

|  | **Group 1 predictions** | **Group 2 predictions** | **Group 3 predictions** |
|---|---|---|---|
| Group 1 (caged eggs); n<sub>1</sub>=51 | 49 | 2 | 0 |
| Group 2 (free-range eggs); n<sub>2</sub>=41 | 2 | 35 | 4 |
| Group 3 (organic eggs); n<sub>3</sub>=60 | 0 | 3 | 57 |
| Sensitivity | 96% | 85% | 95% |
| Precision | 96% | 88% | 93% |

It is important to note that the ground-truth labels for Groups 1-3 were assigned based on the information provided on the egg packaging by the respective brands. These ground-truth labels may not be entirely accurate, limiting the achievable classification accuracy, particularly beyond the 90% threshold. As such, the sample size was also intentionally kept moderately small because of the uncertainty associated with these ground-truth labels. Expanding the dataset without first establishing a more reliable labeling method could introduce additional uncertainty and compromise the validity of the classification results. To establish more reliable ground-truth labels, future studies should determine the carotenoid content of each individual egg using direct tests on the yolk following egg opening. Importantly, our results provide a reference standard for evaluating classification performance but do not establish a quantitative framework.

## Discussion

This study demonstrated the potential of a simple, low-cost, and fully optical approach for detecting carotenoid-associated optical signals in chicken eggs, while it remains intact and suitable for consumption. The proposed optical system offers a promising, accessible solution for the egg production industry: with a total hardware cost of less than $1,000, compact footprint (< 25 × 30 × 20 cm), and user-friendly (automated data recording) software, the system could be incorporated into egg grading lines as a non-invasive quality-control tool. By combining brightfield imaging with spectral measurements, distinct optical responses were observed among eggs from different commercial and production sources. In particular, white eggs from caged hens showed no red signal, whereas free-range and organic eggs did, with differences in both spatial distribution and spectral characteristics. The association with carotenoids was supported by injecting β-carotene into caged white eggs, which increased the red signal in all seven eggs. Finally, we obtained a 93% classification accuracy on N = 152 eggs, sorting them into three groups: caged eggs, free-range, and organic/pasture raised eggs.

Beyond quality control, the method addresses several sustainability challenges of the egg supply chain. It could provide an objective check on production claims: because yolk carotenoid profiles differ between organic, free-range and conventional eggs, a non-destructive carotenoid-associated signal could complement paper-based certification and protect producers who invest in higher-welfare systems from unfair competition. It could give consumers who prioritize animal welfare and nutrition additional transparency when choosing eggs. Because yolk pigmentation is controlled through feed formulation, including synthetic xanthophylls subject to regulatory limits, optical screening could help producers monitor pigment deposition and use feed carotenoids more efficiently.

The selectivity of green illumination may explain why this effect has not been reported previously. Green excitation of eggs has been used to study embryonic *in ovo* sexing, but its sensitivity to yolk carotenoids in intact, unfertilized eggs has not, to our knowledge, been reported. Under the near-UV and violet excitation commonly used for fluorescence measurements in eggs, eggshell PpIX emission dominates the spectra of both white and brown eggs^35^.

Several aspects of the proposed method nevertheless require further refinement and optimization. First, the precise origin of the observed peaks has to be fully established, dissociating contributions from the eggshell, egg white, and yolk. Second, the β-carotene injection experiment does not directly establish a quantitative relationship between carotenoid concentration and red signal intensity. Third, optical properties of the illumination light warrant further investigations (e.g. light coherence, scattering and absorption coefficients). Fourth, narrowband excitation is needed to confirm whether the 555-577 nm features arise from resonance Raman scattering. We believe this study will pave the way for a new range of investigations and applications in non-invasive egg quality assessment and food quality control. We also believe this method could be applied to other carotenoid-containing foods, such as cheese.

## Methods

### Carotenoids

Carotenoids are a large family of natural, fat-soluble organic pigments that produce bright red, orange, and yellow colors in plants, algae, fungi, and bacteria^13,14,18^. They are naturally occurring pigments found in a variety of foods, including vegetables (carrot, pumpkin, squash, or sweet potato), leafy green vegetables, and egg yolks^14,15^. They are of nutritional interest because of their antioxidant properties and potential contributions to human health^13,16,17^, including eye health and protection against oxidative stress^42,43^. There are various type of carotenoids: a) α-carotene, abundant in carrots, pumpkins, and winter squash; b) β-carotene in carrots, sweet potatoes, pumpkins, and leafy greens; c) lycopene is in tomatoes, and pink grapefruit; d) lutein in spinach, kale, and other green leafy vegetables; and e) β-cryptoxanthin in mandarins, oranges, papaya, and red peppers^17,18^. They differ in chemical structures, pigmentation, and biological properties, but they all offer potential health benefits to the human body.

In eggs, carotenoids contribute to yolk pigmentation^2,7,18^. Yolk pigmentation arises mainly from the xanthophylls lutein and zeaxanthin and, in many commercial diets, from synthetic xanthophylls such as canthaxanthin, which are permitted as feed additives; β-carotene is a minor yolk component because hens convert it into vitamin A. Carotenoid profiles differ between production systems: organic eggs contain more lutein and zeaxanthin and lack synthetic xanthophylls, allowing laboratory profiling to identify organic eggs. Yolk carotenoids are also nutritionally relevant: one egg can supply up to 30% of the adequate intake of lutein. However, these analyses require breaking the egg, so they apply only to small samples and generate food waste.

### Experimental Arrangement

In our setup (Fig. 1A), the egg (sample) was illuminated from below using a green light-emitting diode (LED) [Thorlabs M530L4] coupled to an achromatic lens [Thorlabs AC254-050-AB]. Light transmitted through the egg was collected by an RGB color camera (Thorlabs CS126CU) equipped with a 50 mm fixed focal length imaging objective (Edmund Optics 86-574 TECHSPEC®) focused on the egg plane. For convenience, a mirror was positioned at a 90° angle to redirect the transmitted light horizontally onto the camera. The illumination LED and camera were remotely controlled by a desktop computer for automated illumination and image acquisition. The optical system was enclosed within a black box to prevent external stray light acquisition.

The LED light source was set at an output power of 50 to 350 mW and the camera exposure time from 15 to 350 ms, depending on eggshell color. The green LED had a nominal peak wavelength around 530 nm with full width at half maximum bandwidth of 35 nm. Camera images were acquired over the camera’s full field of view 4096×3000 pixels, with one image recorded per acquisition. The camera has a pixel size of 3.45 µm, and pixel depth resolution of 12 bits. According to the camera’s spectral response, the blue channel was primarily sensitive (at least 20% of quantum efficiency) to wavelengths of approximately 350-515 nm, the green channel to 475-625 nm, and the red channel to 575-850 nm. For spectral characterization (egg spectrum), an optical fiber (Thorlabs M153L02) of 600 µm diameter and 0.22 numerical aperture was positioned on top of egg and connected to a spectrometer (OZ Optics HROS-100-VIS/NIR-30-5).

Although the red signal was readily discernible in the camera image (for example Fig. 2C, left panel), detecting the corresponding signal with the spectrometer was more challenging for two reasons. First, the optical fiber must be positioned precisely over the localized red-signal region to collect the signal. Second, the fiber had a diameter of 600 *µ*m and therefore sampled a small, localized area, limiting the collected optical power and potentially reducing the signal-to-noise ratio.

### Optical response of eggs from different production systems

In Fig. 2, we quantified the optical response across two different eggshell pigments: white and brown and six different sources:

- Fig. 2A: white eggs from ShopRite Bowl & Basket
- Fig. 2B: white eggs from Walmart Great Value
- Fig. 2C: organic white egg from Bone-In-Food, a farm corporate in New Jersey, whose eggs are Amish pasture-raised eggs (soy- and corn-free).
- Fig. 2D: brown eggs from Marketside cage free
- Fig. 2E: brown eggs from Marketside organic cage free
- Fig. 2F: brown eggs from Bone-In-Food, Amish pasture-raised eggs (soy- and corn-free). Detailed descriptions of the camera image and spectrum of each egg are given in Supplementary Note 4.

The observations from Fig. 2 suggest that, although both brown eggs of Figs. 2E and 2F exhibited a red signal, the egg produced using soy and corn free diet (Fig. 2F) displayed a stronger response, suggesting that the egg of Fig. 2F had a stronger carotenoid-associated signal compared to the one in Fig. 2E. Notably, peaks at 560, 675, and 705 nm were commonly present for the eggs of Figs. 2C, 2E, and 2F, indicating that those peaks are likely to be related to carotenoids. Table 2 summarizes the spectral peaks observed for each egg shown in Fig. 2.

**Table 2:** Summary of the spectral peaks identified for each egg type shown in Fig. 2.

| **Egg type from Fig. 2** | **Illumination peak ~530 nm** | **Prominent peak(s) (nm)** | **Moderately intense peak(s) (nm)** | **Weak peak(s) (nm)** |
|---|---|---|---|---|
| 2A. White, caged (1) | Prominent | - | - | 637 |
| 2B. White, caged (2) | Prominent | - | - | 637, 700 |
| 2C. White, organic | Absent | 560 | 675, 705 | 635, 775 |
| 2D. Brown, free-range | Prominent | 555 | - | 605, 675, 705 |
| 2E. Brown, organic | Moderate | 555, 575 | 615, 675, 705 | - |
| 2F. Brown, pasture | Weak | 675, 705 | 560, 575, 615 | - |

**Table 3:**
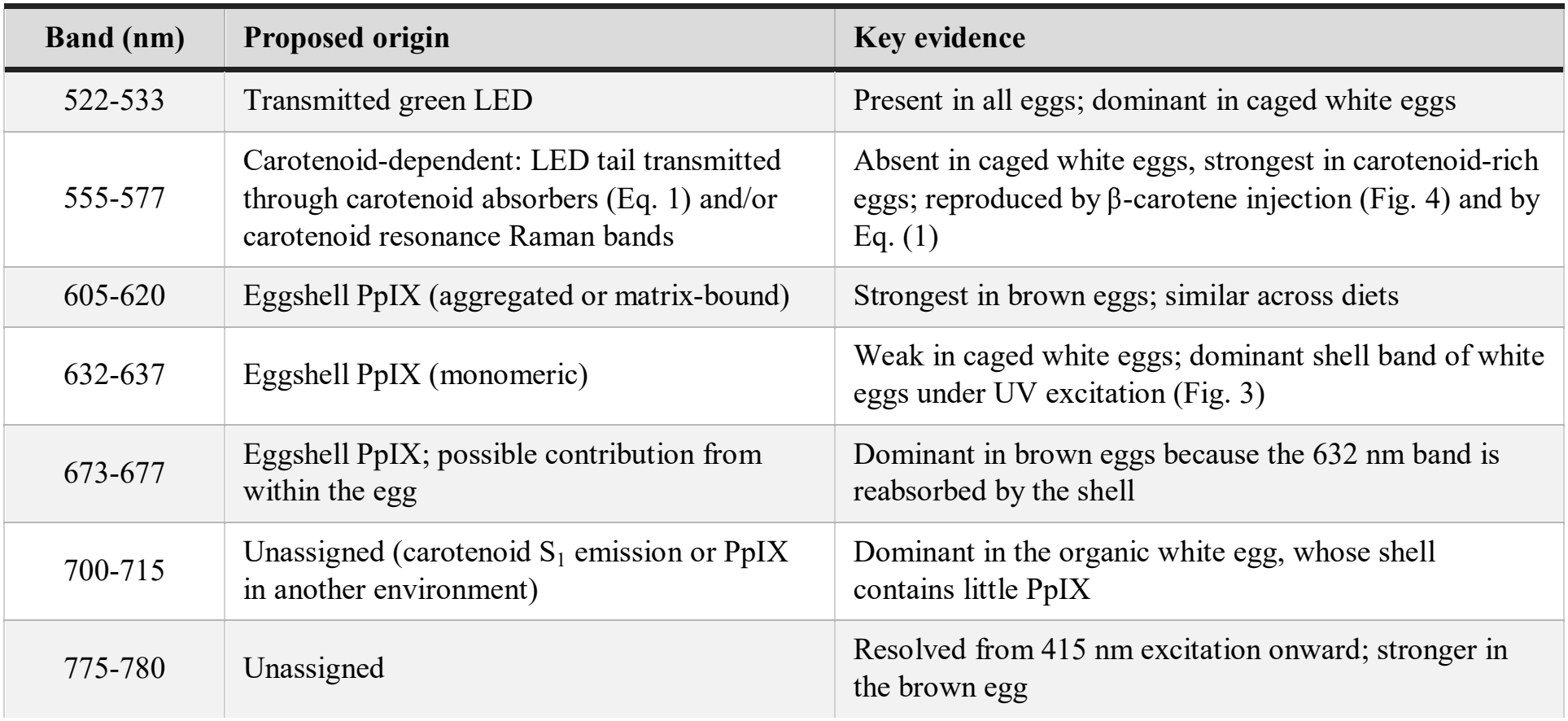
Proposed origin of the spectral features observed under 530 nm illumination, condensed from Supplementary Table S1. PpIX, protoporphyrin IX.

| **Band (nm)** | **Proposed origin** | **Key evidence** |
|---|---|---|
| 522-533 | Transmitted green LED | Present in all eggs; dominant in caged white eggs |
| 555-577 | Carotenoid-dependent: LED tail transmitted through carotenoid absorbers (Eq. 1) and/or carotenoid resonance Raman bands | Absent in caged white eggs, strongest in carotenoid-rich eggs; reproduced by β-carotene injection (Fig. 4) and by Eq. (1) |
| 605-620 | Eggshell PpIX (aggregated or matrix-bound) | Strongest in brown eggs; similar across diets |
| 632-637 | Eggshell PpIX (monomeric) | Weak in caged white eggs; dominant shell band of white eggs under UV excitation (Fig. 3) |
| 673-677 | Eggshell PpIX; possible contribution from within the egg | Dominant in brown eggs because the 632 nm band is reabsorbed by the shell |
| 700-715 | Unassigned (carotenoid S<sub>1</sub> emission or PpIX in another environment) | Dominant in the organic white egg, whose shell contains little PpIX |
| 775-780 | Unassigned | Resolved from 415 nm excitation onward; stronger in the brown egg |

### Dependence on illumination wavelength

In Fig. 3, we investigated whether the red signal persisted under different illumination wavelengths. Both a caged white egg and an organic brown egg were imaged under five incoherent LED light illumination conditions: 395 nm ultraviolet (UV), 415 nm violet, 470 nm blue, 530 nm green, and 625 nm red light. As shown in Fig. 3, the optical response varied with the illumination wavelength. Interpretation from the camera images is challenging due to the change in illumination wavelength (color), altering the intensity distribution of the camera’s red, green, and blue (RGB) channels. The spectra provide a more reliable qualitative basis for comparing the optical responses under different illumination conditions. Spectra recorded under each illumination wavelength are described in detail in Supplementary Note 4.

Figure 3C quantified the red-to-illumination signal ratio using both camera and spectrometer measurements. At shorter illumination wavelengths (*λ*<470 nm), both eggs exhibit detectable spectrum; however, the red-to-illumination ratio decreases more rapidly with increasing wavelength for the white egg than for the brown egg. Notably, under green-light illumination (530 nm), the white egg exhibited a negligible signal, whereas the brown egg retained a strong response. These findings suggest that green light, or illumination within a similar wavelength range, may be particularly suitable for carotenoid detection, as it enables differentiation between the two egg types.

The photon energy increases as the illumination wavelength decreases, according to 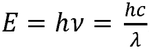. However, at *λ*=395 nm and *λ*=415 nm, the similar responses of both eggs do not require a higher-energy mechanism. They are consistent with the absorption spectrum of eggshell PpIX ^35,37^, which is excited most efficiently through its Soret band (excitation maximum near 398 nm) and emits at approximately 632 and 673 nm^35^. Under 395 and 415 nm illumination, both eggs therefore exhibited shell PpIX emission: the white egg showed both bands (635 and 675 nm), whereas in the brown egg the 632 nm band is reabsorbed by the more concentrated pigment, leaving a dominant, broader band near 675 nm^35^. Carotenoid-related signals therefore do not contribute substantially below 470 nm.

At 470 nm, PpIX is excited only through its weaker Q bands, and differences between the caged white and organic brown eggs begin to emerge. At 530 nm, the differences are most pronounced: the white egg, with its low shell PpIX content, shows little emission, whereas the brown egg retains a strong signal that includes shell PpIX emission (615-620 nm) and carotenoid-dependent features (555-577 nm). At 625 nm, the excitation lies beyond the main PpIX absorption bands and close to its emission wavelengths, and no signal beyond the illumination peak was resolved.

Under green illumination, the 615-620 nm band coincides with eggshell PpIX emission^31,35^, whereas the 555-577 nm features are absent from caged white eggs and strongest in carotenoid-rich eggs, and are therefore the features most directly related to carotenoid content (Table S1).

### Injection of β-carotene into a white egg (caged)

To investigate the relationship between the red signal and carotenoid content, we injected β-carotene into caged white eggs that initially exhibited no red signal (Fig. 4). The suspension was prepared by dispersing 100 mg of a cold-water-dispersible dietary supplement powder (1% β-carotene; BulkSupplements.com; Fig. S1) in 5 mL of 1× phosphate-buffered saline (PBS) with thorough shaking and gentle warming, giving approximately 20 mg/mL powder (about 0.20 mg/mL β-carotene in aggregated form). A 2 mL volume, containing approximately 0.4 mg β-carotene and 40 mg of excipients, was injected into each egg. The excipients do not absorb at 530 nm and therefore cannot contribute to emission, but the dispersed particles scatter light (Fig. S1).

The differences in results between the camera and spectrometer measurements may be attributed to several experimental factors. First, in the cold-water-dispersible formulation, β-carotene is present as aggregates encapsulated in a starch matrix (Fig. S1), so the injected material forms a heterogeneous dispersion of particles rather than a solution. Consequently, the red signal is spatially heterogeneous. The camera, which captures a relatively large field of view, can readily visualize the spatial distribution of these localized red signals. In contrast, the optical fiber samples a small region (0.6 mm in diameter), making the measured signal highly dependent on whether the fiber is positioned directly above a β-carotene cluster or not. This makes it more challenging to obtain a strong and consistent spectral response. Second, the β-carotene suspension was injected above the yolk rather than directly into it.

Accurate injection into the yolk is technically challenging without image guidance, as the needle must penetrate the yolk membrane without passing too deeply. Furthermore, puncturing the yolk membrane can cause the yolk to rupture. Because the suspension was deposited above the yolk, it did not initially mix directly with the yolk contents. Note that over the following minutes, the injected suspension gradually spreads and settles within the egg, changing the spatial distribution of the red signal.

### UV-Vis characterization of the carotenoid formulation

The β-carotene source was a commercial cold-water-dispersible dietary supplement powder (Beta Carotene 1% CWS powder, BulkSupplements.com) standardized to 1% β-carotene (4,500 µg retinol activity equivalents per 900 mg serving), containing starch sodium octenyl succinate, maltodextrin, ascorbic acid, vitamin E and tricalcium phosphate as excipients. Absorbance spectra of the powder dispersed in water (0.025, 0.05, 0.1, 0.2 and 0.5 mg/mL) and mixed in ethanol (0.1, 0.2, 0.5, 1 and 5 mg/mL) were recorded from 200 to 800 nm at 1 nm intervals with a UV-1600PC UV-Vis spectrophotometer, using cuvettes with a 1 cm path length against the corresponding solvent. Spectra were smoothed with a 9-point Savitzky-Golay filter and corrected for scattering by subtracting the mean absorbance between 740 and 800 nm, where carotenoids do not absorb; only spectra with maximum absorbance below ≈1 were used for quantitative fits. The band position and vibronic structure of the dissolved fraction were compared with those of all-trans β-carotene, and the absorbance expected in ethanol was calculated using E^1%^ _1 cm_ = 2540 at 450 nm^34^. Details of the analysis and of the LED transmission model are given in Supplementary Notes 1 and 2.

### Accuracy in Detecting Premium Chicken Eggs

We developed an algorithm to classify RGB camera images of eggs into three distinct groups according to their red-signal patterns and expected nutritional characteristics:

- **Group 1 - No detectable red signal (lower nutritional quality)**: This group includes eggs commonly labeled as caged or conventionally produced, with no detectable carotenoid-associated red signal. These eggs are expected to provide protein and total fat but may contain relatively low levels of carotenoids.
- **Group 2 - Diffuse red signal (intermediate or variable nutritional quality)**: This group is associated with eggs commonly marketed as free-range or vegetarian-fed. These eggs are expected to exhibit a diffuse red signal, at a lower level than eggs in Group 3. Depending on the hens’ diet and rearing conditions, they may contain elevated levels of certain nutrients, such as vitamins A and E and/or omega-3 fatty acids, but are not necessarily expected to have high carotenoid concentrations.
- **Group 3 - Concentrated red signal (potentially higher nutritional quality)**: This group is associated with eggs of high carotenoid contents (e.g. golden yolk) from hens raised under organic and/or pasture-raised conditions. This group is characterized by a concentrated red-signal region approximately corresponding to the yolk area. These eggs are expected to exhibit the highest carotenoid concentrations and may also contain elevated levels of vitamins A and E and omega-3 fatty acids.

The groups contained the following egg sources:

**Group 1 (total of n**_**1**_**=51):** white eggs from ShopRite Bowl & Basket and Walmart Great Value.

**Group 2 (total of n**_**2**_**=41):** brown eggs from Marketside free-range, and Lidl cage free.

**Group 3 (total of n**_**3**_**=60):** eggs (white, green, or brown) from Bone-In Amish pasture-raised eggs (soy- and corn-free), and Vital Farms Organic Pasture-Raised.

## Data Availability

The datasets generated during and/or analyzed during the current study are available from the corresponding author upon reasonable request.

## Notes

### Competing Interest Statement

The authors have declared no competing interest.

