## Supplemental Document for "Optical Assessment of Egg Nutritional Content from Carotenoid Green-Light Spectroscopy"

^*^Correspondence: Simon Mahler ([smahler@stevens.edu](mailto:smahler@stevens.edu)).

**Contents**

Supplementary Note 1. UV-Vis characterization of the carotenoid formulation used for injection

Supplementary Note 2. Model of LED transmission through carotenoid absorbers and expected carotenoid Raman band positions

Supplementary Note 3. Yolk carotenoid contents reported in the literature and estimated yolk absorbance

Supplementary Note 4. Detailed description of the spectra in main text Figs. 2 and 3

Supplementary Fig. S1. Absorbance of the β-carotene formulation in water and ethanol

Supplementary Fig. S2. Modeled transmission of the measured green LED through carotenoid absorbers

Supplementary Table S1. Assignment of the spectral features observed in intact eggs

Supplementary Table S2. Spectral parameters of the β-carotene formulation

Supplementary Table S3. Expected carotenoid resonance Raman band positions for different excitation wavelengths

Supplementary Table S4. Carotenoid contents of chicken egg yolk reported in the literature

Supplementary References

| **Band (nm)** | **Proposed origin** | **Evidence** | **Confidence** |
| --- | --- | --- | --- |
| 522-533 | Transmitted green LED | Present in all eggs; dominant in caged white eggs | High |
| 555-577 (560/575) | Carotenoid-dependent: resonance Raman bands (ν_3_/ν_2_ ≈ 560-565 nm, ν_1_ ≈ 577 nm for 530 nm excitation) and/or long-wavelength tail of the LED transmitted through carotenoid absorbers (spectral filtering) | Absent in caged white eggs, weaker in free-range brown egg, strongest in carotenoid-rich eggs; positions match Raman shifts (Table S3)^S1^; filtering of the measured LED reproduces the band for a peak absorbance of 3.5-6 (Supplementary Note 2), as does β-carotene injection (main text Fig. 4) | Carotenoid link high; mechanism to be tested |
| 605-620 | Eggshell PpIX in aggregated or matrix-bound environments | Strongest in brown eggs, similar across diets; PpIX emission under 532 nm excitation spans 560-720 nm^S2^ | Moderate to high |
| 632-637 | Monomeric PpIX Q(0,0) emission, eggshell | Emission at 632 nm in white and brown chicken shells^S3^; maximum near 628 nm under 532 nm excitation^S2^; weakly present in caged white eggs | High |
| 673-677 | Monomeric PpIX second vibronic band, eggshell (673 nm); possible additional contribution from within the egg | 673 nm band in shells^S3^; reabsorption of the 632 nm band in brown shells makes 673 nm dominant, as at 395 nm excitation (Fig. 3) | High for shell contribution |
| 700-715 | Unassigned; candidates are carotenoid S1 → S0 emission (zeaxanthin S1 = 14,030 cm^−1^ ≈ 713 nm^S4^) and PpIX in another environment | Dominant in the organic white egg (Fig. 2C), where shell PpIX is low and the 632 nm band would otherwise dominate^S3^ | Low to moderate |
| 775-780 | Unassigned; possibly a vibronic sideband of the 700-715 nm emitter | Resolved from 415 nm excitation onward, stronger in the brown egg; not explained by second-order diffraction under 470 or 530 nm excitation | Low |

**Supplementary Table S1 | Assignment of the spectral features observed in intact eggs.** Peak positions are those observed under 530 nm illumination unless stated otherwise (main text Figs. 1-4 and Tables 2 and 3). PpIX, protoporphyrin IX.

Eggshell pigments: PpIX is the major pigment of brown shells and is present at lower concentrations in white shells, where it is detectable by fluorescence^S3^; eggshell fluorescence from several hen breeds has been attributed to PpIX and biliverdin^S5^.

### Supplementary Note 1. UV-Vis characterization of the carotenoid formulation used for injection

#### Materials and measurements

The β-carotene used in the injection experiments was a commercial cold-water-dispersible (CWS) dietary supplement powder (Beta Carotene 1% CWS powder, BulkSupplements.com). The label specifies 4,500 µg retinol activity equivalents (RAE) per 900 mg serving; with the conversion of 2 µg supplemental β-carotene per µg RAE, this corresponds to 9 mg β-carotene per 900 mg, that is, 1% (w/w). The listed excipients are starch sodium octenyl succinate, maltodextrin, ascorbic acid, vitamin E and tricalcium phosphate. In CWS formulations, β-carotene is encapsulated in a modified-starch matrix so that it disperses in water.

The powder was dispersed in water at 0.025, 0.05, 0.1, 0.2 and 0.5 mg/mL and mixed in ethanol at 0.1, 0.2, 0.5, 1 and 5 mg/mL (concentrations refer to the powder; the corresponding labeled β-carotene concentrations are 100-fold lower). Absorbance spectra were recorded from 200 to 800 nm at 1 nm intervals (slow response mode) with a UV-1600PC UV-Vis spectrophotometer, using cuvettes with a 1 cm path length against the corresponding solvent.

#### Data processing

Spectra were smoothed with a 9-point, second-order Savitzky-Golay filter. Because carotenoids do not absorb above about 600 nm, absorbance in the 740-800 nm region reflects turbidity and scattering, as recommended for carotenoid-containing extracts^S6^; the mean absorbance in this region was subtracted as a flat baseline. Spectra with maximum absorbance above about 1 (the 5 mg/mL ethanol sample) were excluded from quantitative fits because photometric accuracy decreases at high absorbance^S6^. The expected absorbance of fully dissolved β-carotene in ethanol was calculated with E^1%^_1 cm_ = 2540 at 450 nm^S7^, which corresponds to a molar absorption coefficient of about 1.36 × 10^5^ L mol^−1^ cm^−1^.

#### Results

**Identity and isomeric state of the dissolved fraction.** In ethanol, the formulation showed the three-band vibronic absorption characteristic of all-trans β-carotene, with a maximum at 446-451 nm and a shoulder near 475 nm (Fig. S1b, Table S2). This agrees with the reported maxima of β-carotene at 448 nm in hexane^S8^ and 450 nm in ethanol^S7^. Formation of cis isomers produces a hypsochromic shift, loss of vibronic fine structure and a characteristic cis peak near 338 nm^S8^. The ethanol spectra retained clear fine structure, and the absorbance at 338 nm was 16-18% of the main band, indicating that a minor cis fraction cannot be excluded but that the dissolved β-carotene is predominantly all-trans.

**Aggregation in water.** Dispersed in water, the same powder exhibited a band red-shifted by about 50 nm (maximum at 496-498 nm, with shoulders at about 466 and 481 nm) and broadened (FWHM 113-119 nm, compared with 79-93 nm in ethanol). The band shape was independent of concentration between 0.025 and 0.5 mg/mL (Fig. S1a, Table S2), indicating that the aggregates are formed in the commercial formulation rather than on dilution. Red-shifted, broadened bands of this type are characteristic of aggregated or microcrystalline β-carotene in water-dispersible formulations. Similar red shifts, to 540 nm for β-carotene and 528 nm for zeaxanthin, have been reported for carotenoids aggregated in aqueous bovine serum albumin solutions^S9^.

**Overlap with the green illumination.** Weighted over the measured LED emission (Fig. S2a), the aggregated form absorbs at 46% of its peak absorbance, whereas the monomeric form absorbs at only 0.7% (Fig. S1c). The aggregated β-carotene injected into eggs is therefore more than 60 times more effective at absorbing the green illumination than dissolved β-carotene.

**Concentration dependence.** The baseline-corrected absorbance at the band maximum was linear in powder concentration in water (slope 1.695 per mg/mL, R^2^ = 1.000, 0.025-0.5 mg/mL) and at 450 nm in ethanol (slope 0.245 per mg/mL, R^2^ = 0.9999, 0.1-1 mg/mL) (Fig. S1d). At 5 mg/mL in ethanol, the absorbance fell to about 80% of the linear prediction and the band was distorted (apparent maxima at 454, 463 and 475 nm), consistent with strong scattering and a solubility limit.

**Label content and extraction efficiency.** The integrated absorbance (380-600 nm) of the aqueous dispersion was 225-233 nm per mg/mL of powder for concentrations of 0.1 mg/mL and above, close to the 208 nm per mg/mL expected for 1% β-carotene with the ethanol band shape and E^1%^_1 cm_ = 2540. Although integrated absorbance is only approximately conserved on aggregation, this agreement indicates that the powder contains approximately the labeled β-carotene content. In contrast, the absorbance at 450 nm in ethanol was only 7-9% of that expected for complete dissolution (Table S2), indicating that ethanol does not release β-carotene from the starch matrix; the flat, wavelength-independent baseline in ethanol (0.091 absorbance units per mg/mL of powder, R^2^ = 0.999) is consistent with large undissolved particles. Quantification of CWS formulations, or of yolk carotenoids, therefore requires dispersion in water followed by extraction into a solvent such as acetone or hexane, as in standard methods^S7,S10^.

**Scattering.** The aqueous dispersion showed a wavelength-dependent scattering baseline that increased linearly with concentration (0.329 absorbance units per mg/mL of powder at 740-800 nm, R^2^ = 0.995), corresponding to about 20% of the peak absorbance.

#### Implications for the injection experiment

The injected suspension was prepared from 100 mg of powder in 5 mL of 1× PBS (20 mg/mL powder; about 0.20 mg/mL β-carotene). Each 2 mL injection therefore delivered about 0.4 mg β-carotene together with about 40 mg of excipients. Extrapolating the aqueous calibration, the suspension had an absorbance of about 34 cm^−1^ at 496 nm and about 18 cm^−1^ at 530 nm before mixing with the egg contents. The injected β-carotene was thus present in a strongly green-absorbing, aggregated form, together with scattering particles. The excipients do not absorb at 530 nm and therefore cannot emit, but the particles scatter light, which can increase the path length of light within the egg and the collection of eggshell protoporphyrin emission. An excipient-only (placebo) injection is required to separate these contributions. The injected dose is comparable to the total carotenoid content of a whole yolk (Supplementary Note 3).

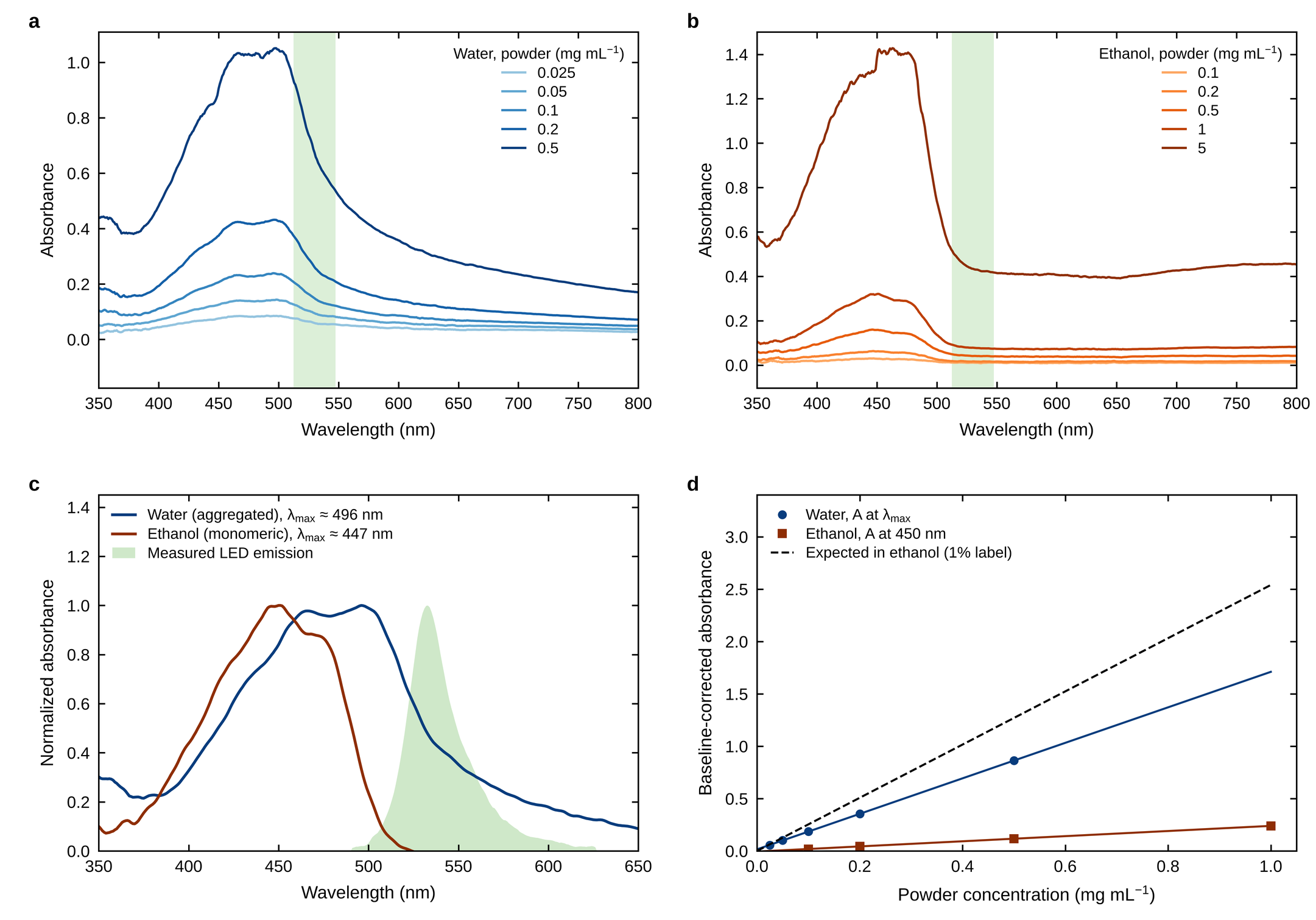

**Supplementary Fig. S1 | Absorbance of the β-carotene formulation used for injection.** **a**, Powder dispersed in water (0.025-0.5 mg/mL). **b**, Powder in ethanol (0.1-5 mg/mL). Green bands mark the illumination LED (530 nm, 35 nm FWHM). **c**, Normalized, scatter-corrected spectra showing the 50 nm red shift of aggregated β-carotene in water relative to monomeric β-carotene in ethanol and its overlap with the measured LED emission (shaded). **d**, Baseline-corrected absorbance at the band maximum (water, ≈496 nm) or at 450 nm (ethanol) versus powder concentration; lines are linear fits (≤1 mg/mL); the dashed line is the absorbance expected for complete dissolution of the labeled 1% β-carotene in ethanol (E^1%^_1 cm_ = 2540 at 450 nm). Path length 1 cm.

| **Solvent** | **Powder (mg/mL)** | **β-Carotene, label (µg/mL)** | **λ_max_ (nm)** | **A_max_** | **A_530_/A_max_** | **FWHM (nm)** | **Scattering offset A_740-800_** | **Recovery vs label (ethanol)** |
| --- | --- | --- | --- | --- | --- | --- | --- | --- |
| Water | 0.025 | 0.25 | 491 | 0.055 | 0.53 | 113 | 0.030 | - |
| Water | 0.05 | 0.5 | 497 | 0.103 | 0.53 | 114 | 0.040 | - |
| Water | 0.1 | 1.0 | 496 | 0.186 | 0.52 | 113 | 0.053 | - |
| Water | 0.2 | 2.0 | 496 | 0.354 | 0.52 | 114 | 0.078 | - |
| Water | 0.5 | 5.0 | 498 | 0.863 | 0.56 | 119 | 0.187 | - |
| Ethanol | 0.1 | 1.0 | 446 | 0.020 | ≈0 | 79 | 0.010 | 7.2% |
| Ethanol | 0.2 | 2.0 | 446 | 0.046 | ≈0 | 88 | 0.017 | 8.8% |
| Ethanol | 0.5 | 5.0 | 446 | 0.118 | ≈0 | 85 | 0.041 | 9.2% |
| Ethanol | 1 | 10 | 451 | 0.240 | ≈0 | 84 | 0.080 | 9.4% |
| Ethanol | 5 | 50 | 463* | 0.973 | ≈0 | 93 | 0.453 | 7.3% |

**Supplementary Table S2 | Spectral parameters of the β-carotene formulation.** Absorbances are baseline-corrected (mean of 740-800 nm subtracted) and refer to a 1 cm path length.

*Distorted band (apparent maxima at 454, 463 and 475 nm); excluded from linear fits. Recovery is the absorbance at 450 nm relative to that expected for complete dissolution of the labeled β-carotene.*

### Supplementary Note 2. Model of LED transmission through carotenoid absorbers and expected carotenoid Raman band positions

To test whether absorption by carotenoids could produce the band observed at 555-577 nm in carotenoid-rich eggs, we modeled the spectrum of the green LED transmitted through an absorber with the measured spectral shapes. The LED emission spectrum, *L*(λ), was measured with a spectrometer (Fig. S2a). It peaked at 533 nm, matching the peak observed through caged white eggs, with a FWHM of 28 nm and, unlike a Gaussian, had an extended long-wavelength tail (13% of the peak intensity at 575 nm and 6% at 590 nm). The transmitted spectrum *T*(λ) was calculated with Eq. (1) of the main text, log_10_[*T*(λ)/*L*(λ)] = −*A*_max_*a*(λ), where *A*_max_ is the peak absorbance of the absorber along the optical path and *a*(λ) is the normalized, baseline-corrected absorbance spectrum of either aggregated β-carotene (water dispersion, 0.2 mg/mL) or monomeric β-carotene (ethanol, 1 mg/mL) from Supplementary Note 1. Scattering within the egg was neglected, and the LED spectrum was set to zero outside the continuous region above three times its noise level (about 1% of the peak).

For the monomeric spectrum, which absorbs little beyond 520 nm, the transmitted peak did not move for any absorbance. For the aggregated, green-absorbing spectrum, the transmitted peak shifted to 553 nm at *A*_max_ = 3.5, 556 nm at *A*_max_ = 4, 565 nm at *A*_max_ = 5.75 and 577 nm at *A*_max_ = 6, while about 5%, 3.5%, 1.1% and 1% of the LED power was transmitted (Fig. S2b,c). A Gaussian LED centered at 530 nm with 35 nm FWHM would require *A*_max_ ≈ 13-22 for the same shifts, with about 10^−5^ or less of the light transmitted, so the long-wavelength tail of the LED is essential. A whole yolk containing about 20 mg/kg carotenoids has a peak absorbance of roughly 15 along a 3 cm path (Supplementary Note 3), and the injected β-carotene suspension had an absorbance of about 18 cm^−1^ at 530 nm (Supplementary Note 1). Spectral filtering by carotenoid absorption can therefore account for the 555-577 nm band and for the shift of the transmitted peak from 530 to 565 nm observed after β-carotene injection (main text Fig. 4B). Because yolk carotenoids are mainly lutein and zeaxanthin bound to lipoproteins rather than aggregated β-carotene, the aggregated spectrum is only an approximation of the absorption edge of the yolk, which remains to be measured in intact eggs.

Under resonance excitation, carotenoids exhibit three strong Raman bands: ν_1_ (C=C stretching, ≈1525 cm^−1^), ν_2_ (C-C stretching, ≈1157 cm^−1^) and ν_3_ (CH_3_ rocking, ≈1005 cm^−1^)^S1^. Their expected positions for several excitation wavelengths are listed in Table S3. With 530 nm excitation they fall at 560, 565 and 577 nm, coinciding with the observed features (563, 568 and 580 nm for the measured LED peak at 533 nm). Because Raman bands move with the excitation wavelength, whereas emission bands do not and absorption cannot shift a narrowband line, repeating the measurement with narrowband (laser) excitation at two wavelengths (for example, 520 and 532 nm) will distinguish Raman scattering from spectral filtering and emission. LED-excited carotenoid Raman measurements have been demonstrated with spectrally filtered LEDs^S1^.

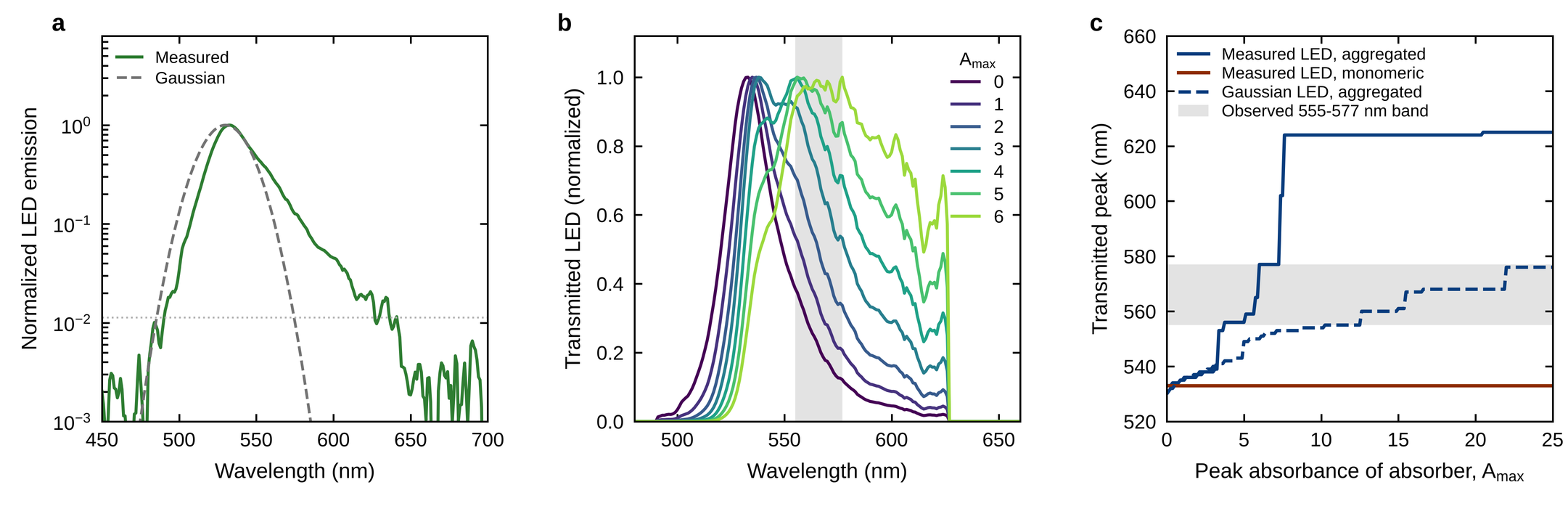

**Supplementary Fig. S2 | Modeled transmission of the measured green LED through carotenoid absorbers.** **a**, Measured LED emission spectrum (log scale) compared with a Gaussian centered at 530 nm with 35 nm FWHM; the dotted line marks three times the noise level. **b**, Measured LED spectrum transmitted through aggregated β-carotene with increasing peak absorbance *A*_max_ (main text Eq. 1); the grey band marks the 555-577 nm feature observed in carotenoid-rich eggs. **c**, Position of the transmitted peak versus *A*_max_ for aggregated (water) and monomeric (ethanol) β-carotene spectral shapes, with the measured LED and with the Gaussian LED. Steps reflect the 1 nm sampling of the measured spectra.

| **Excitation (nm)** | **ν_3_ (≈1005 cm^−1^)** | **ν_2_ (≈1157 cm^−1^)** | **ν_1_ (≈1525 cm^−1^)** |
| --- | --- | --- | --- |
| 520 | 548.7 | 553.3 | 564.8 |
| 530 | 559.8 | 564.6 | 576.6 |
| 532 | 562.1 | 566.9 | 579.0 |
| 533* | 563.2 | 568.0 | 580.2 |

**Supplementary Table S3 | Expected carotenoid resonance Raman band positions (nm) for different excitation wavelengths.** Calculated as λ = 10^7^/(10^7^/λ_exc_ − Δν), with Δν in cm^−1^. *Measured peak of the LED used in this study (Supplementary Note 2).

**Supplementary Note 3. Yolk carotenoid contents reported in the literature and estimated yolk absorbance**

Yolk pigmentation is dominated by the xanthophylls lutein and zeaxanthin, together with synthetic xanthophylls (canthaxanthin and β-apo-8′-carotenoic acid ethyl ester) permitted as feed additives in conventional diets; β-carotene is a minor component^S7^. Organic eggs contain more lutein and zeaxanthin and lack synthetic xanthophylls, allowing organic and conventional eggs to be distinguished by carotenoid profiling^S11^. Reported contents are summarized in Table S4.

For an order-of-magnitude estimate of yolk absorbance, a total carotenoid content of 20 mg/kg yolk (density ≈1 g/mL) corresponds to about 20 µg/mL; with E^1%^_1 cm_ ≈ 2500 at 450 nm^S7^, the peak absorbance is about 5 cm^−1^, or about 15 across a 3 cm yolk. The 0.4 mg of β-carotene injected per egg is comparable to the 0.2-1.5 mg of total carotenoids contained in a whole yolk of about 17 g at 12-87 mg/kg^S7,S10^.

| **Source** | **Eggs analyzed** | **Method** | **Reported contents** |
| --- | --- | --- | --- |
| Islam & Schweigert (2015)^S7^ | Chicken eggs from floor and free-range systems (Berlin) | HPLC | Total 12-21 mg/kg yolk; lutein 3.4-17.7, zeaxanthin 0.7-1.5, canthaxanthin 0-6.9, β-apo-8′-carotenoic ester 0-9.3, β-carotene 0.13-1.15 mg/kg yolk |
| Bovšková et al. (2014)^S10^ | Commercial eggs (Czech market) | AOAC spectrophotometry (as β-carotene) | 11-87 mg/kg yolk; yolk color (Roche 4-13) not correlated with carotenoid content |
| van Ruth et al. (2011)^S11^ | Organic, free-range and barn eggs (48 farms, plus market set) | HPLC-DAD profiling with k-nearest neighbors | Organic, free-range and barn eggs predicted with 100%, 100% and 84% success; 35 of 36 market eggs correctly classified |

**Supplementary Table S4 | Carotenoid contents of chicken egg yolk reported in the literature.**

### Supplementary Note 4. Detailed description of the spectra in main text Figs. 2 and 3

These descriptions were moved from the Methods of the main text. Figure and table numbers refer to the main text.

#### Eggs from different production systems (main text Fig. 2)

The caged white eggs in Figs. 2A and 2B exhibited similar spectral responses, with no discernible red signal in either the camera images or the measured spectra; only the green illumination signal can be observed. In contrast, the white egg in Fig. 2C, which was produced by free-range hens fed an organic, soy- and corn-free diet, exhibited a localized red-signal region, visible as a red signal in the camera image. The measured spectrum of the white egg in Fig. 2C exhibited a broader and shifted peak around 560 nm compared to those observed in Figs. 2A and 2B, with a full width at half maximum (FWHM) of approximately 45 nm. In addition, more peaks can be observed at approximately 635, 677, 705, and 775 nm, which we attribute to the red signal observed in the RGB camera image. Note that the peaks at 677 and 705 nm are the most prominent. We observed similar results across five eggs within each category.

Brown eggs from three different sources were scanned in Fig. 2D to 2F. The brown egg of Fig. 2D, from a free-range hen, exhibited no red signal in the RGB camera. From the optical spectrum, the illumination peak (530 nm) is the most prominent peak, followed by a peak at 555 nm. In addition, more peaks can be observed at approximately 555, 605, 677, and 705 nm. Note that peaks at 555 (or 560), 677, and 705 nm were also present in the organic white egg shown in Fig. 2C. However, their intensities are comparable to that of the illumination peak, whereas the corresponding peaks observed in Fig. 2C exhibit substantially higher intensities than the illumination peak, explaining why a red signal is or is not observed with the RGB camera.

The brown egg of Fig. 2E, labeled as organic, exhibits a red signal across nearly the entire egg, with slightly higher intensity in the central region. Its spectrum exhibits peaks at 530 nm (illumination peak), 560, 575, 615, 677, and 705 nm. The peaks at 560 and 575 nm are the strongest. Note that peaks at 555 (or 560), 675, and 705 nm were also present in the organic white egg shown in Fig. 2C. However, their intensities are comparable to that of the illumination peak, whereas the corresponding peaks observed in Fig. 2C exhibit substantially higher intensities than the illumination peak. Therefore, these findings suggest that this egg has a weaker carotenoid-associated signal compared to the one in Fig. 2C.

The brown egg of Fig. 2F, free-range, organic and pasture raised brown egg, corn and soy free diet, exhibited a localized and intense red signal near the center, overlapping with the yolk area. The spectra exhibited peaks at 575, 615, 675, and 705 nm, as well as a weak illumination peak at 530 nm. Note that peaks at 575 (or 560), 675, and 705 nm were also present in the organic white egg shown in Fig. 2C. Their intensities are significantly higher than that of the illumination peak, as in Fig. 2C, indicating that both eggs had a similar signal strength.

#### Dependence on illumination wavelength (main text Fig. 3)

At λ=395 nm (UV LED), both the white caged egg, and the brown organic and pasture-raised egg exhibited equivalent spectral response: a prominent peak around 675 nm. In addition, the white egg exhibited a side peak at 635 nm. The peak near 675 nm was slightly broader for the brown egg, with a full width at half maximum (FWHM) of approximately 64 nm (665-729 nm), compared with 47 nm (665-712 nm) for the white egg.

At λ=415 nm (violet LED), the spectral responses remained similar to those observed at 395 nm. The illumination peak at 415 nm became detectable in the white egg spectrum, suggesting a decrease in the fluorescence-to-illumination signal ratio. Additionally, a peak began to emerge at approximately 780 nm, more prominent in the brown egg spectrum.

At λ=470 nm (blue LED), the trend was confirmed for the white egg, for which the illumination peak became comparable in intensity to the fluorescence peak. For the brown egg, the peak at approximately 780 nm became clearly discernible, and the previously observed peak near 675 nm resolved into two distinct peaks, centered at approximately 675 nm and 715 nm.

At λ=530 nm (green LED), only the illumination peak was observed in the white egg spectrum, consistent with the results shown in Fig. 2A. In contrast, the brown egg spectrum remained similar to that obtained under blue-light illumination, with two additional discernible peaks: one corresponding to the illumination wavelength near 530 nm and another at approximately 620 nm. The spectrum of the brown egg was equivalent to the one observed in Fig. 2F, having the same peaks.

At λ=625 nm (red LED), only the illumination peak can be observed for both the white egg and the brown egg.
